# The human neutrophil peptide 1 (HNP-1) supports an immune checkpoint therapy-responsive melanoma microenvironment through monocyte activation and tertiary lymphoid structure-associated signalling

**DOI:** 10.64898/2026.12.11.772579

**Authors:** Lowie Adyns, Eline Berghmans, Mieke Gouwy, Gilles Breugelmans, Julia Boerjan, Aster Flour, Lotte Vanbrabant, Nele Berghmans, Noëmie Pörtner, Jana Schobyn, Patrick Matthys, Geert Baggerman, Paul Proost, Sofie Struyf

## Abstract

**Introduction:** Human neutrophil peptides (HNPs), belonging to the α-defensin family have recently emerged as potential biomarkers of response to immune checkpoint inhibitors (ICIs) in non-small cell lung cancer. Whether HNPs contribute to anti-tumour immunity and predict immunotherapy response in melanoma remains unclear.

**Methods:** Public datasets from patients with metastatic melanoma treated with ICIs were analysed for HNP expression. Functional effects of HNP-1 were investigated using melanoma (SK-MEL-28) and peripheral blood mononuclear cell (PBMC) co-cultures, cytokine profiling, cell sorting, RNA sequencing, and complementary analyses of purified monocytes and NK cells.

**Results:** Across independent melanoma datasets, DEFA1/HNP-1 expression showed a consistent trend towards higher levels in responders to ICI therapy. In melanoma-PBMC co-cultures, HNP-1 induced sustained secretion of CXCL8, IL-1β, IL-17 and IFN-γ, indicating enhanced inflammatory and anti-tumour signalling. Transcriptomic profiling revealed broad immune activation characterized by upregulation of chemokines involved in recruitment of anti-tumoral leukocytes, increased expression of cytokines and cytotoxic effector genes, and induction of tertiary lymphoid structure-associated mediators (CXCL13, CCL19, LTA). Concurrently, melanoma cells downregulated tumour-promoting genes (EGF, ADAMTS16, BCL11A) and increased expression of apoptosis-associated caspases. Mechanistic studies identified CD14⁺ monocytes as primary targets of HNP-1, which directly induced inflammatory, chemotactic and immune-organizing transcriptional programs. In contrast, HNP-1 did not directly activate NK cells.

**Conclusion:** HNP-1 promotes a pro-inflammatory, immune-permissive melanoma microenvironment and links innate immune activation to anti-tumour effector pathways. These findings provide mechanistic support for HNPs as candidate predictive biomarkers of ICI response in melanoma and warrant further validation in prospective clinical cohorts.

## Introduction

Melanoma, the most aggressive form of skin cancer, represents a growing global health burden. If current trends continue, the annual number of new melanoma cases is projected to exceed 500,000 by 2040 (1). Despite advances in prevention and early detection, melanoma remains characterized by a high metastatic potential, with 5-year survival dropping from approximately 90% for localized disease to 40-50% for stage IV melanoma (2–4). Historically, treatment options for metastatic melanoma were limited and produced modest clinical benefit. However, the introduction of targeted therapies and, in particular, immune checkpoint inhibitors has dramatically improved patient outcomes and transformed the therapeutic landscape of advanced disease (3,5–7). As a result, long-term survival rates have increased substantially over the past decade (3,4,6,7).

Immune checkpoint inhibitors (ICIs) targeting CTLA-4 and PD-1/PD-L1 have transformed the treatment landscape of advanced melanoma by restoring anti-tumour T-cell activity (8). Combined blockade of CTLA-4 and PD-1 has demonstrated superior efficacy compared with monotherapy, resulting in durable responses and substantial long-term survival benefits for a significant proportion of patients (9,10). Nevertheless, approximately half of melanoma patients fail to derive meaningful clinical benefit from ICI therapy and may still be exposed to immune-related adverse events and considerable healthcare costs (11,12). Consequently, the identification of robust predictive biomarkers remains a major unmet need in melanoma immunotherapy.

Depending on the ICI therapy, 74-90% of patients develop immune-related adverse events (irAEs), which can affect all organ systems, unnecessarily worsening the quality of life of non-responding patients (11). Hence, better stratification of patients is necessary, as the currently used biomarkers to predict therapy response (tumour PD-L1 expression, tumour mutational burden, presence of tumour-infiltrating lymphocytes etc.) are not accurate enough (13). As targeted therapies are used more frequently, biomarker research is increasingly valuable. New biomarkers that are readily applicable in clinical settings and provide more reliable predictions of ICI therapy response are urgently needed across different cancer types (14). Biomarkers expressed within the tumour microenvironment (TME) are particularly interesting, as they can provide deeper insights into tumour biology and the intricate relation between the tumour cells and their surrounding microenvironment (14). Recently, the human neutrophil peptides 1, 2 and 3 (HNP-1, HNP-2 and HNP-3; or HNPs), also known as α-defensins, have been identified as new potential predictive biomarkers in non-small cell lung cancer (NSCLC) (15). Including these biomarkers alongside PD-L1 expression, the current biomarker, in pretreatment patient biopsies improved the prediction of anti-PD-(L)1 ICI treatment outcome in NSCLC compared with PD-L1 alone. The false positive rate (FPR) for therapy response was 64% based on PD-L1 expression alone, while this lowered to 16% when HNPs were included in the analysis. HNPs are mostly known as peptides with antimicrobial, antiviral and cytotoxic properties that are abundantly present in the azurophilic granules of neutrophils. However, they are also reported to act as alarmins having immune stimulating properties, possibly forming a bridge between the innate and adaptive immune system (16–18). For example, HNPs have been reported to attract T cells, monocytes, mast cells and immature dendritic cells (imDCs) (19–24). Additionally, HNPs trigger the release of pro-inflammatory mediators such as interleukin (IL)-1β, IL-6, CXCL5 and type I interferons (IFN) by different cell types, thereby amplifying the immune response (25–29). Indeed, when A549 NSCLC cells were co-cultured *in vitro* with peripheral blood mononuclear cells (PBMCs) in the presence of HNP-1, a decrease in cancer cell proliferation was observed, together with an increase in IFN-γ production (15). In a follow-up study, it was demonstrated that HNP-1 enhanced pathways related to dendritic cell maturation and antigen presentation in the A549 cells, as well as production of cytokines, enhancing both arms of the immune system (30). This suggests that within the NSCLC TME, HNPs might mediate a more sustainable and effective anti-tumour response (30). Here, we provide evidence for immune-stimulating effects of HNP-1 in melanoma-PBMC co-cultures using cell-specific transcriptomics. We also explored existing datasets to assess the biomarker potential of HNPs for predicting therapy response in melanoma.

## Materials and methods

### Cell cultures

SK-MEL-28 melanoma cells were maintained at 37°C in a humidified incubator with 5% CO_2_. Cells were cultured in Dulbecco’s Modified Eagle Medium (DMEM) 4.5 g/L D-glucose + GlutaMAX w/o pyruvate (Gibco, Thermo Fisher, Paisley, Scotland, UK) supplemented with 10% foetal bovine serum (FBS, Sigma-Aldrich, F7524), 1% sodium pyruvate 100 mM (Gibco, Thermo Fisher), 1% minimum essential medium nonessential amino acids (MEM NEAA, Gibco, Thermo Fisher), and 0.12% sodium bicarbonate (Gibco, Thermo Fisher).

PBMCs were isolated from whole blood (≈10 mL) or buffy coats (≈40 mL) obtained from healthy donors via the Red Cross (Mechelen, Belgium). Samples were diluted 1:2 in Dulbecco’s phosphate-buffered saline without calcium and magnesium (DPBS) and layered onto Pancoll Human (density 1.077 g/mL, PAN-Biotech, Aidenbach, Germany). Following centrifugation at 600 g for 30 min, the PBMC layer was collected, diluted with DPBS, and washed twice by centrifugation at 218 g for 10 min. The final cell pellet was resuspended in appropriate culture medium. Cell numbers were determined using Türk’s solution, and adjusted to the desired concentration prior to use in co-culture experiments on day 2. For the natural killer (NK) co-culture experiments, NK cells were isolated from PBMCs by negative magnetic selection using the EasySep™ Human NK Cell Enrichment Kit (STEMCELL Technologies, Vancouver, Canada) according to the manufacturer’s instructions. Purified NK cells were used directly for melanoma co-culture and flow cytometry experiments. For the CD14^+^ monoculture experiments, CD14⁺ monocytes were purified from PBMCs by positive magnetic selection using CD14 MicroBeads and LS columns (Miltenyi Biotec, Bergisch Gladbach, Germany) according to the manufacturer’s instructions. Purified cells were used directly for monoculture stimulation experiments.

SK-MEL-28 cells were co-cultured with PBMCs in the presence or absence of synthetic HNP-1. On day 1, tumor cells were detached using trypsin-ethylenediaminetetraacetic acid (EDTA) and seeded (100 µl per well at 100,000 cells/mL) in flat-bottom 96-well plates for evaluation of cytokine production. For the cell sorting/RNA-seq experiments, 100,000 cells were seeded in 1 mL in a 12-well plate. On day 2, PBMCs were isolated and resuspended in SK-MEL-28 culture medium. PBMCs were added at a volume of 50 µL per well in the 96-well plates, and 500 µL per well in the 12-well plates, in a 10-fold ratio compared to the SK-MEL-28 cells. Wells without PBMCs received an equivalent volume of culture medium to ensure equal final volumes. Synthetic HNP-1 peptide was then added according to the experimental design. Supernatant was collected at different time points to perform enzyme-linked immunosorbent assays (ELISA). Cell sorting is explained further in the methods section. Alternatively, to assess whether HNP-1 directly activates NK cells, SK-MEL-28 melanoma cells were seeded in 6-well plates at approximately 1.3 × 10⁵ cells/well and allowed to adhere overnight. The following day, purified human NK cells were added at 5 × 10⁵ cells/well and cultured either alone or together with melanoma cells in the presence or absence of HNP-1 (1 µM). Recombinant IL-15 (20 ng/mL) was included as a positive control for NK-cell activation. After 18 h of incubation, culture supernatants were collected for cytokine measurements and cells were harvested for flow cytometric analysis. For the CD14+ monocultures, cells were cultured in Roswell Park Memorial Institute (RPMI) medium supplemented with 2% FBS and gentamicin at a density of 2.5 × 10⁶ cells/mL in 6-well plates. Monocytes were stimulated with HNP-1 (1 µM) or cultured in medium alone as control. After 6 h of incubation at 37°C and 5% CO₂, cells were harvested and total RNA was isolated for bulk RNA sequencing. Independent biological replicates from multiple donors were included in the analysis.

### Lentiviral transduction

SK-MEL-28 cells were seeded in six-well plates at varying densities and allowed to adhere overnight. At 70–80% confluency, cells were transduced with a blasticidin-resistant lentiviral vector encoding nucleus-retaining green fluorescent protein (GFP), kindly provided by D Daelemans (Molecular Genetics and Therapeutics in Virology and Oncology Research Group, KU Leuven, Belgium), in the presence of 8 µg/mL polybrene (to aid viral entry). Cells were maintained under selection for approximately 7 days with regular medium replacement. Successful transduction was confirmed by GFP fluorescence using the IncuCyte S3 live-cell imaging system (Sartorius, Göttingen, Germany).

### HNP-1 synthesis and oxidation

HNP-1 was synthesized in-house using an Activo-P11 automated peptide synthesizer (Activotec, Cambridge, UK) employing standard Fmoc solid-phase peptide synthesis, based on the protocol of De Zutter *et al.* (31). Following synthesis, peptides were cleaved from the resin and side-chain protecting groups were removed using an acidolytic deprotection protocol, except for the two outer cysteines that were protected with an acetamidomethyl (Acm) group. This way a two-step oxidation could be performed based on the protocol of Mandal *et al.*, as correct oxidation and thereby tertiary structure is crucial for HNP-1’s biological activity (32). After oxidation, reverse-phase high performance liquid chromatography (RP-HPLC) was performed for purification, coupled to an electrospray ionization – ion trap mass spectrometer (Amazon SL, Bruker, Bremen, Germany) for identification. The final HPLC-grade product was tested for LPS in an endotoxin test assay, which was negative (< 3 pg LPS/mg HNP-1).

### Cytokine protein analyses

Cytokine concentrations were determined using sandwich ELISAs performed with DuoSet ELISA kits [human IL-1β (DY201-05), human IL-17 (DY317-05) and human IFN-γ (DY285B-05); Bio-Techne, Minneapolis, USA) according to the manufacturer’s instructions.

Multiplex cytokine analysis was performed using MSD U-PLEX, R-PLEX and V-PLEX electrochemiluminescence immunoassays (Meso Scale Discovery, Rockville, MD, USA), including a custom V-PLEX panel (IL4, IL6, IL10, IL13), a U-PLEX assay for CCL19 (MIP-3β), and an R-PLEX assay for CXCL13 (BLC/BCA-1). Assays were performed according to the manufacturer’s instructions and read on an MSD SECTOR Imager instrument. Concentrations were determined using plate-specific standard curves.

### NK cell activation assay

Purified human NK cells were cultured either alone or in co-culture with SK-MEL-28 melanoma cells in the presence or absence of HNP-1. As a positive control for NK-cell activation, recombinant IL-15 (20 ng/ml) was added to parallel cultures. After incubation, NK-cell activation and cytotoxicity markers including CD69, CD107a, perforin, granzyme A, granzyme B and granzyme K were assessed by flow cytometry (see **Supplementary Table 1** for all antibody or reagent details). Supernatants was collected and analysed for granzyme B and TNF-α secretion by ELISA according to the manufacturer’s instructions (R&D Systems, Minneapolis, Minnesota, USA).

### Flow Assisted Cell Sorting

On day 5 of the co-culture experiment adherent cells were detached using the TrypLE™ Express Enzyme (Gibco) and pooled with collected non-adherent cells. Unstained cells were put aside as control, as well as non-GFP-transduced SK-MEL-28 cells. Fc blocker (Miltenyi Biotec) was added and cells were incubated on ice for 15 min. Labelling with the appropriate fluorescently labelled monoclonal antibodies, anti-CD45 (AF700, clone HI30; BioLegend, San Diego, CA, USA), anti-CD14 (PE-Cy7, clone 61D3; eBioscience, San Diego, CA, USA) and the viability dye Zombie Aqua (Biolegend) was performed in the dark for 20 min on ice (see **Supplementary Table 1** for all antibody or reagent details). Lastly the cells were washed and diluted in flow assisted cell sorting (FACS) buffer (PBS, 2mM EDTA and 2% FCS) at densities between 0.5 to 1 x10^6^ per mL, ready for sorting with a BD FACSAria Fusion using FACSDiva software (v9.7) (Becton Dickinson, Franklin Lakes, NJ, USA). Events were first gated on forward scatter (FSC)-A versus side scatter (SSC)-A to exclude debris, followed by doublet discrimination using FSC-A/FSC-H and SSC-A/SSC-H. Live single cells were identified by exclusion of a fixable viability dye, after which GFP expression and CD45 and CD14 expression were used to define target populations. Sorting was performed using a 100-µm nozzle at 20 psi in 4-way purity mode with a frequency of 30 kHz. Attenuation and Sweet Spot were enabled, and side stream voltages were set according to instrument optimization. Populations sorted included GFP⁺ cells, CD45⁺CD14⁺ cells, and CD45⁺CD14⁻ cells.

### RNA isolation and sequence analysis

Following cell sorting, RNA was isolated from the three sorted populations (GFP⁺, CD45⁺CD14⁺, and CD45⁺CD14⁻ cells) using the RNeasy Mini Kit (Qiagen) according to the manufacturer’s instructions. The RNA concentration and purity were determined using a NanoDrop spectrophotometer (Isogen Life Science, De Meern, The Netherlands), and isolated RNA was used immediately or stored at −80 °C until further processing.

Purified RNA samples from 4 different co-cultures and 5 different monocultures were sent to Novogene (Munich, Germany) for sequencing. Quality cleanup of the sequencing data was done and STAR alignment was performed in a Linux environment. Differential gene expression in cell populations of co-cultures treated with medium versus HNP-1 was investigated using the DESeq2 Bioconductor R package (33). Normalized gene counts were consulted to compare and plot gene expression, and Gene Set Enrichment Analysis was performed using the GSEA_4.4.0 desktop software (34).

### Integrated analysis of CD14⁺ monoculture and co-culture transcriptional responses

To compare intrinsic and immune context–dependent effects of HNP-1 on CD14⁺ monocytes, differential gene expression results from CD14⁺ monoculture experiments were integrated with those obtained from CD14⁺ cells isolated from melanoma–PBMC co-cultures. In the coculture setting, CD14⁺ cells were analysed in the presence of the full PBMC compartment, including CD14⁻ immune populations. For both conditions, HNP-1-induced transcriptional responses were quantified as log₂ fold changes (HNP-1 versus control) based on DESeq2 size factor–normalized gene counts. Genes detected in both datasets were retained for comparative analysis. For each gene, log₂ fold changes in CD14⁺ monocultures were plotted against corresponding values from CD14⁺ cells in co-cultures. Genes were classified as shared responders (|log₂FC| > 0.5 in both conditions), monoculture specific responders, co-culture specific responders, or non-responsive. Immune focused over representation analysis was performed on the shared responder gene set using Gene Ontology Biological Process annotations, with removal of generic parent terms to accentuate biologically relevant immune pathways. Selected immune pathways were further examined using pathway restricted fold change scatter plots, in which individual genes were visualized according to their response in monoculture and in the immune complex co-culture context. All analyses and visualizations were performed in R using custom scripts.

### Public melanoma datasets

Publicly available RNA-sequencing datasets were analysed to assess *DEFA1* (the gene encoding HNP-1 and HNP-2), *DEFA3* (the gene encoding HNP-3), *MPO* (encoding myeloperoxidase) and *ELANE* (encoding neutrophil elastase) expression in melanoma patients treated with immune checkpoint inhibitors. Transcriptomic data were retrieved from the Gene Expression Omnibus (GEO, NCBI) repository using the GREIN online analysis platform and included four independent cohorts of metastatic melanoma patients. The first dataset (Du et al., GSE168204) comprised biopsies from patients receiving anti-PD-1/PD-L1 monotherapy, with samples collected primarily pretreatment and a subset collected during treatment (35). The second dataset (Auslander et al., GSE115821) included biopsies from patients treated with anti-PD-1 or anti-CTLA-4 therapy, collected pre- and/or on-treatment (36). The third dataset (Hugo et al., GSE78220) included pretreatment biopsies of anti-PD-1 treated patients (37). The final dataset (Riaz et al., GSE91061) included pre- and on-treatment biopsies from patients with advanced melanoma, who progressed on ipilimumab (anti-CTLA-4) or were ipilimumab-naive, and subsequently received anti-PD-1 therapy (nivolumab or pembrolizumab) (38). Normalized gene expression values for *DEFA1, DEFA3, MPO* and *ELANE* were extracted and compared between responder and non-responder groups as defined in the original studies. Complete response (CR), partial response (PR) and stable disease (SD) were seen as responders, progressive disease (PD) as non-responder.

Proteomic data from metastatic melanoma patients treated with anti-PD1 immunotherapy were obtained from a previously published cohort (39). In this dataset, tumour samples from 74 patients were analysed using mass spectrometry, including 40 patients with complete or partial response (CR/PR), 27 with progressive disease (PD), and 7 patients with stable disease (SD). Tumour biopsies were collected mainly prior to treatment initiation and classified according to standard radiological response criteria (39). For the present analysis, protein groups containing the α-defensins DEFA1 and DEFA3 were identified based on their protein identifiers. Due to the high sequence similarity between these proteins and their indistinguishability in mass spectrometry workflows, their signal was treated as a combined measure of DEFA1/3 expression. For each patient, a single expression value was calculated by averaging the corresponding quantified intensities across relevant protein groups. To explore the potential influence of response classification, an alternative grouping strategy was applied in which patients with stable disease (SD) were included in the responder category. In this definition, responders comprised CR, PR, and SD patients, while non-responders included only PD patients. Expression values were log2-transformed (as provided) and compared between groups. Descriptive statistics including mean and median expression levels were calculated per group. To compare group-wise expression differences, boxplots with overlaid individual data points were generated. These summarize the median, interquartile range, and distribution of DEFA1/3 expression within each response group.

## Results

### *DEFA1* expression is upregulated in ICI-therapy responding patients

To investigate whether HNP-1 to -3 may similarly predict immunotherapy response in melanoma, as previously shown in NSCLC, publicly available datasets were consulted. In four separate datasets, a trend towards a higher *DEFA1* expression (the *DEFA1* gene encodes both HNP-1 and HNP-2) in metastatic melanoma was observed in responding patients compared to non-responders. *DEFA1* expression was compared between responders and patients with progressive disease (PD) across pooled cohorts. While median *DEFA1* expression appeared higher in responders compared to PD (median 0.076 vs 0.023 CPM, TMM-normalized), this difference did not reach statistical significance. Notably, substantial inter-individual variability was observed in both groups, with a subset of samples displaying markedly elevated *DEFA1* expression (**Figure 1A**). Next, to investigate correlations with neutrophil presence in the tumour samples, *DEFA3*, *MPO* and *ELANE* (NE) expression was analysed. *DEFA1* expression was significantly correlated with neutrophil-associated genes *MPO* and *ELANE* in the overall cohort (*MPO*: ρ = 0.24, p = 0.002; *ELANE*: ρ = 0.30, p < 0.001), consistent with its association with neutrophil-related transcriptional activity. Stratified analysis revealed a distinct pattern between clinical subgroups. In responders, *DEFA1* showed moderate and statistically significant correlations with both *MPO* (ρ = 0.36, p = 0.001) and *ELANE* (ρ = 0.39, p < 0.001), indicating a relatively coordinated neutrophil-associated gene expression program. In contrast, these correlations were reduced in non-responders, with no significant association observed for *MPO* (ρ = 0.11, p = 0.34) and only a weak correlation for *ELANE* (ρ = 0.23, p = 0.049).

**Figure 1:**
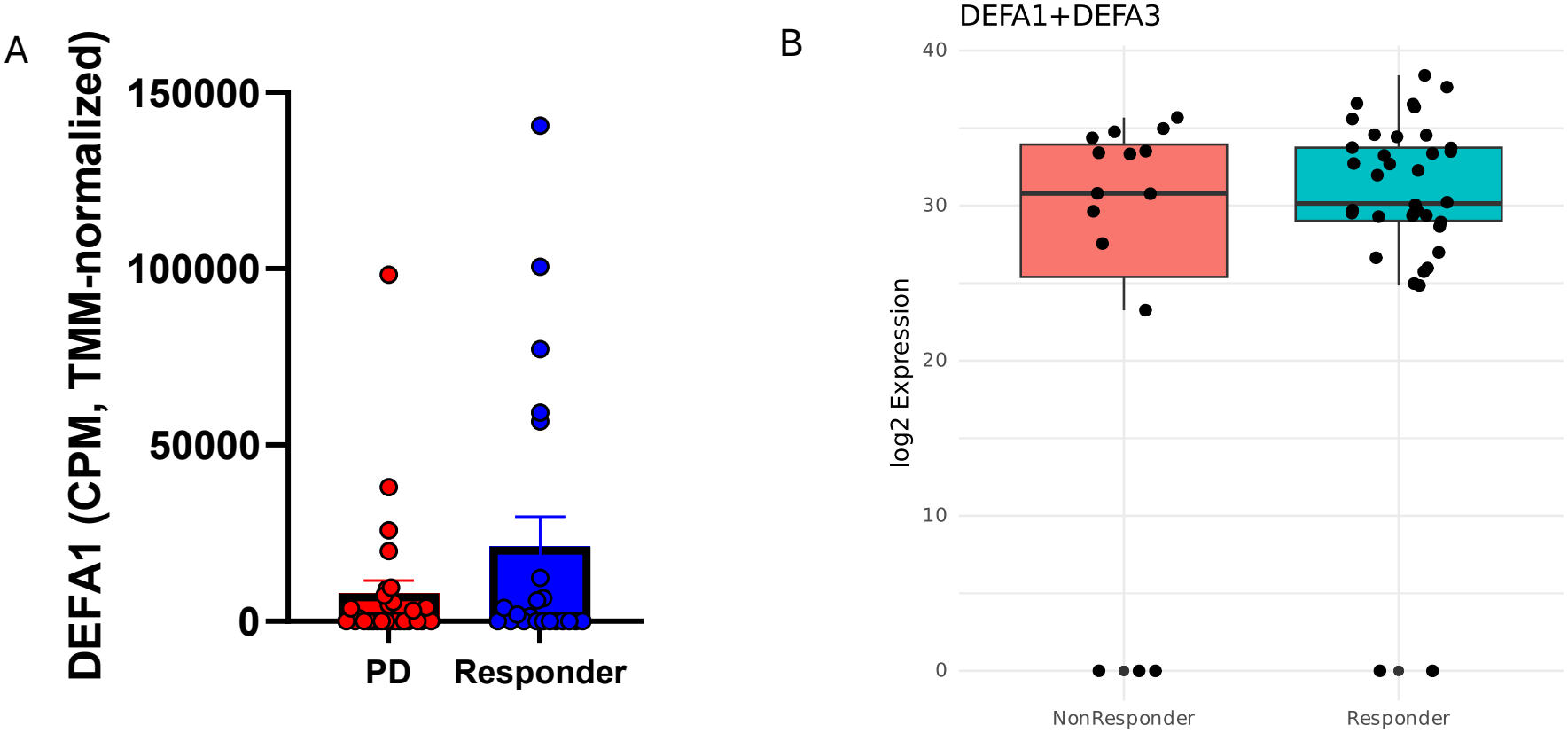
DEFA1 expression in responders show an upward trend compared to patients with progressive disease. (**A**) Transcriptomics: *DEFA1* expression (TMM-normalized counts per million, CPM) is shown for patients classified as responders or progressive disease (PD). Each point represents an individual sample. Central bars indicate median values. While median *DEFA1* expression was higher in responders, the difference between groups was not statistically significant (Wilcoxon rank-sum test, p = 0.18). Includes GSE168204, GSE115821, GSE78220 and GSE91061 (see Materials & Methods for more information). Notable inter-sample variability and the presence of high-expression outliers are observed in both groups. Graphs show transcriptomic expression values as normalized CPM/TMM counts of *DEFA1*, based on bulk RNA-sequencing data publicly available through the Gene Expression Omnibus (GEO, NCBI) database. (**B**) Proteomics: Boxplots showing combined DEFA1/3 protein expression (log2 scale) in melanoma patients treated with anti-PD1 therapy (Harel et al, (39)). Responders include patients with complete response (CR), partial response (PR), and stable disease (SD), while non-responders include patients with progressive disease (PD). Individual data points are overlaid, with boxes representing the interquartile range and the horizontal line indicating the median. Mean expression is increased in responders (≈29.8 vs ≈25.5 log2 units). **Alt text:** Comparison of DEFA1 and DEFA1/3 expression between melanoma patients responding and not responding to immune checkpoint therapy. Transcriptomic and proteomic analyses show a trend toward higher defensin expression in responders, although substantial inter-patient variability and overlap between groups are present and differences are not statistically significant.

Notably, *DEFA1* strongly correlated with *DEFA3* in both responders (ρ = 0.55, p < 1×10⁻⁷) and non-responders (ρ = 0.59, p < 3×10⁻⁸), consistent with shared regulation of alpha-defensin genes across conditions. Together, these findings indicate that while *DEFA1* is linked to neutrophil-associated signatures, the coordination between *DEFA1* and canonical neutrophil markers is attenuated in progressive disease, suggesting altered organisation of neutrophil-related transcriptional programs in non-responders.

In the proteomics dataset, DEFA1/3 expression levels were slightly higher in responders compared to non-responders, as reflected by an increased mean expression (≈29.8 vs ≈25.5 log2 units) and an upward shift in the lower IQ value (**Figure 1B**). Although not statistically significant, the consistent trend across datasets suggests a biological association between DEFA1 expression and therapy response. Given the limited transcriptional activity of neutrophils and their reliance on pre-formed granule-stored peptides, mRNA levels may underestimate the functional contribution of HNPs, underscoring the importance of complementary proteomic analyses. In addition, it is possible that mass spectrometry imaging (as performed by Berghmans et al. on NSCLC biopsies (15)), might be better to detect HNP expression than the processing method used in this public melanoma dataset.

### HNP-1 elevates IL-1β, IL-17 and IFN-γ secretion in SK-MEL-28/PBMC co-culture supernatant

Co-culture experiments revealed that, as early as 16 hours after HNP-1 addition, increased levels of the pro-inflammatory cytokine IL-1β were detected in the supernatant (**Figure 2A**). These increased IL-1β levels persisted after 72 hours (**Figure 2B**). Interestingly, IL-17, another pro-inflammatory cytokine known to promote antimicrobial peptide and chemokine production, was also increased in the HNP-treated co-cultures (**Figure 2C**), but only after 72 hours (16 hours data in **Suppl. Figure 1**), suggesting that IL-17 production was triggered downstream of IL-1β signalling. IFN-γ, a well-known anti-tumour mediator, was similarly elevated in HNP-1 stimulated co-cultures after 72 hours (**Figure 2D**). Notably, HNP-1 stimulation of monocultures of either SK-MEL-28 cells or PBMCs did not stimulate cytokine production (data not shown), implicating that the presence of both cell types is required. Together, these data demonstrate that HNP-1 induces a coordinated and time-dependent inflammatory response in tumour–immune co-cultures, which in an *in vivo* context would be expected to promote anti-tumour immunity.

**Figure 2:**
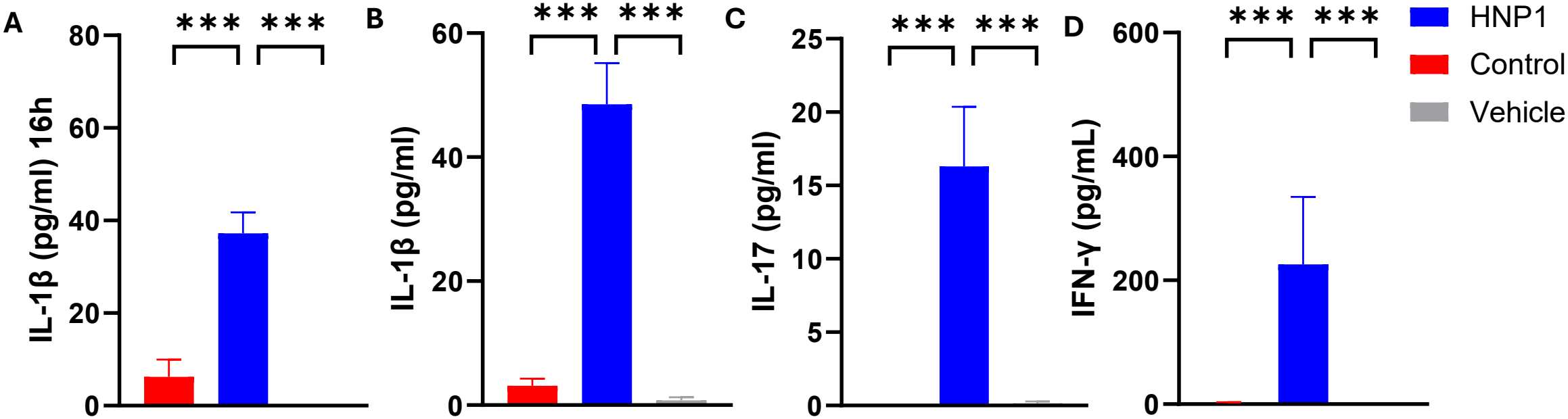
HNP-1 increases pro-inflammatory IL-1β, IL-17 and IFN-γ secretion by SK-MEL-28 cells co-cultured with PBMCs. SK-MEL-28 melanoma cells were co-cultured with PBMCs and either remained untreated (control), or were treated with HNP-1 (28 nM) or vehicle control. Cytokine levels in supernatants of the three different co-culture conditions collected after 16 (**A**) or 72 hours (**B, C, D,**) of stimulation were determined by ELISA. Bars represent mean ± SEM (n=3 for A-C; n=2 for **D**). Three replicates per condition were analysed in a single co-culture. Group differences were analysed with a Kruskal–Wallis test, followed by Dunn’s multiple comparisons test. p < 0.01 (**), p < 0.001 (***), p < 0.0001 (****) **Alt text:** Cytokine measurements from melanoma–PBMC co-cultures treated with HNP-1. HNP-1 increases IL-1β secretion at early and late time points and elevates IL-17 and IFN-γ levels after prolonged stimulation, indicating induction of inflammatory and anti-tumour immune signalling.

### RNA-sequencing of HNP-1 treated co-cultures reveals a broad pro-inflammatory, anti-tumoral landscape

Cells from GFP-transduced SK-MEL-28/PBMC co-cultures, following either control or HNP-1 stimulation for 72 hours, were sorted using flow cytometry. RNA was isolated and a robust bulk RNA-seq dataset was generated from three distinct populations: GFP^+^ melanoma cells (referred to as ‘Mel’), CD45^+^CD14^+^ monocytes (referred to as ‘CD14^+^’) and CD45^+^CD14^-^ mononuclear cells (**Suppl. Figure 2**). Quality control, alignment, and differential gene expression analyses revealed transcriptomic signatures consistent with a pro-inflammatory environment in HNP-1-stimulated co-cultures. First, chemokine expression was generally increased in both melanoma cells and CD14^+^ monocytes compared to co-cultures without HNP-1 (**Figure 3A**), indicating enhanced recruitment and activation potential of multiple immune effector populations, including dendritic cells, NK cells and effector CD8^+^ cells (CCL2, CCL3, CCL4, CCL5, CXCL9, CXCL10, CXCL11, CXCL13, CXCL16) and neutrophils (CXCL1, CXCL2, CXCL3, CXCL5, CXCL6, CXCL8) (40). Complementary with this, chemokine inducers and immune activators, such as IFN-γ, TNF-α, IL-2, and IL-1α/β showed an upward trend (**Figure 3B**). Stimulatory antigen presentation genes such as HLA genes were slightly, though not significantly upregulated in the melanoma cells (**Suppl. Figure 3A**). Integrin genes such as *ITGA1, 2* and *3,* important for cell migration, adhesion and formation of immune synapses, showed an upward trend in the CD14^+^ cells in the presence of HNP-1 (**Suppl. Figure 3B**). Interestingly, HNP-1 treatment triggered expression of genes related to the formation of tertiary lymphoid structures (TLS), such as *CXCL13*, *CCL19* and the potent cytokine lymphotoxin-alpha (encoded by the *LTA* gene) in CD14^+^ cells (**Figure 3C**). This would allow the mounting of a sustained anti-tumour immune response *in vivo*. Killer genes related to cytotoxicity, such as the granzyme genes (*GZM* family) were increased in the CD14^+^ cells, enhancing their ability to kill cancer cells (**Figure 3D**). Importantly, HNP-1 induced an upregulation of IL-15 in the melanoma cells, which makes them more vulnerable to immune attack since IL-15 promotes survival, expansion and cytotoxicity of CD8^+^ T cells and NK cells (**Figure 3D**). In the HNP-1 stimulated melanoma cells, metastasis-related protease genes such as the *ADAMTS* genes showed a downward trend in expression, and specifically *ADAMTS16* was downregulated significantly by the alarmin (**Figure 3E**). Moreover, expression of genes for survival/growth factors, such as EGF, and FGF showed a downward trend, with *EGF* being significantly less expressed after HNP-1 exposure of the co-culture (**Figure 3F**). Additionally, *BCL11A*, known as an oncogene that drives tumour progression and metastasis, was significantly downregulated in the melanoma cells (**Figure 3G**), whereas genes related to apoptosis like *CASP4* and *CASP7* of the caspase family were significantly upregulated in response to HNP-1 administration (**Figure 3G**). To conclude, these data show that HNP-1 shapes the melanoma/PBMC co-cultures into a pro-inflammatory, anti-tumoral landscape, which would support an enhanced ICI-therapy response.

**Figure 3:**
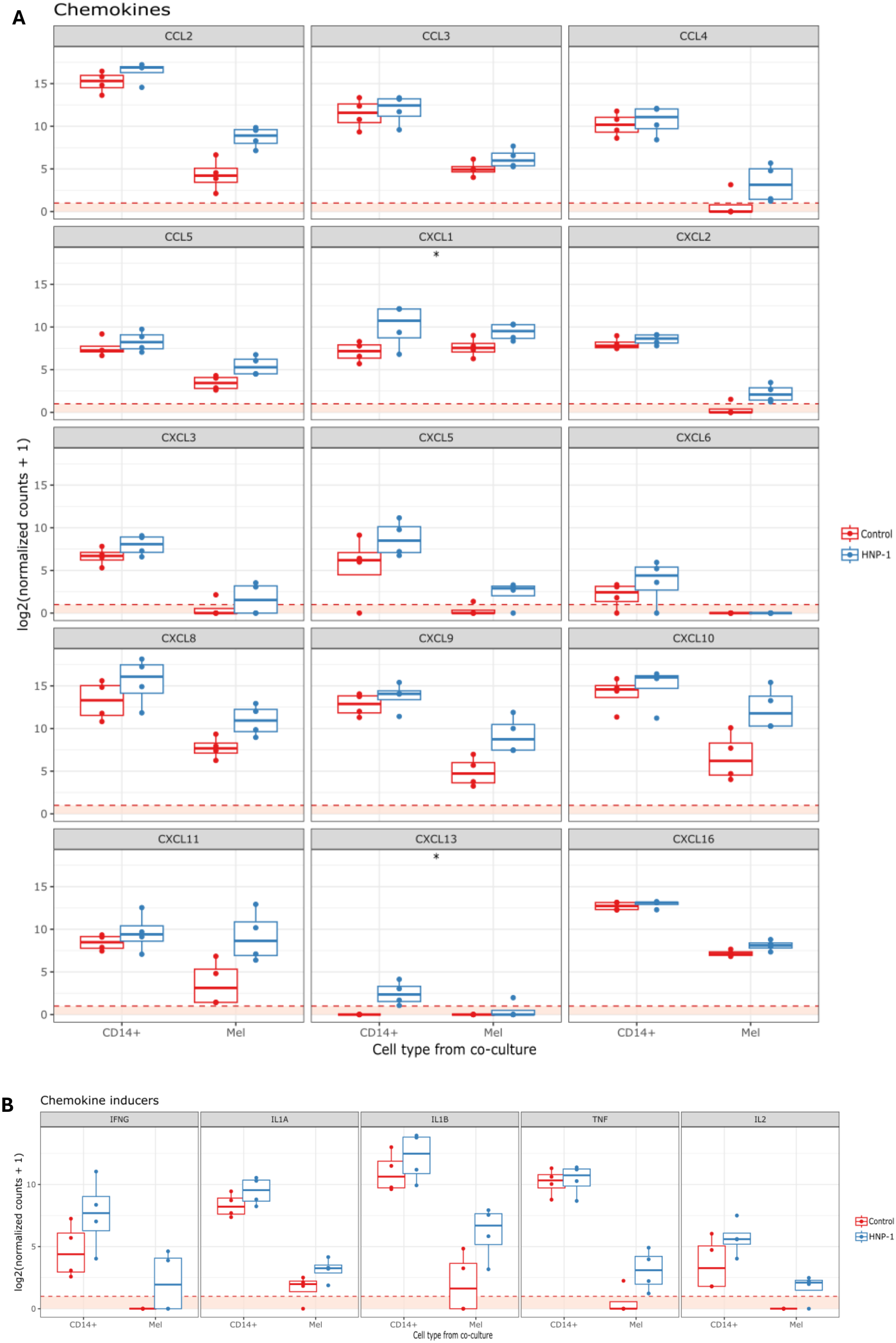
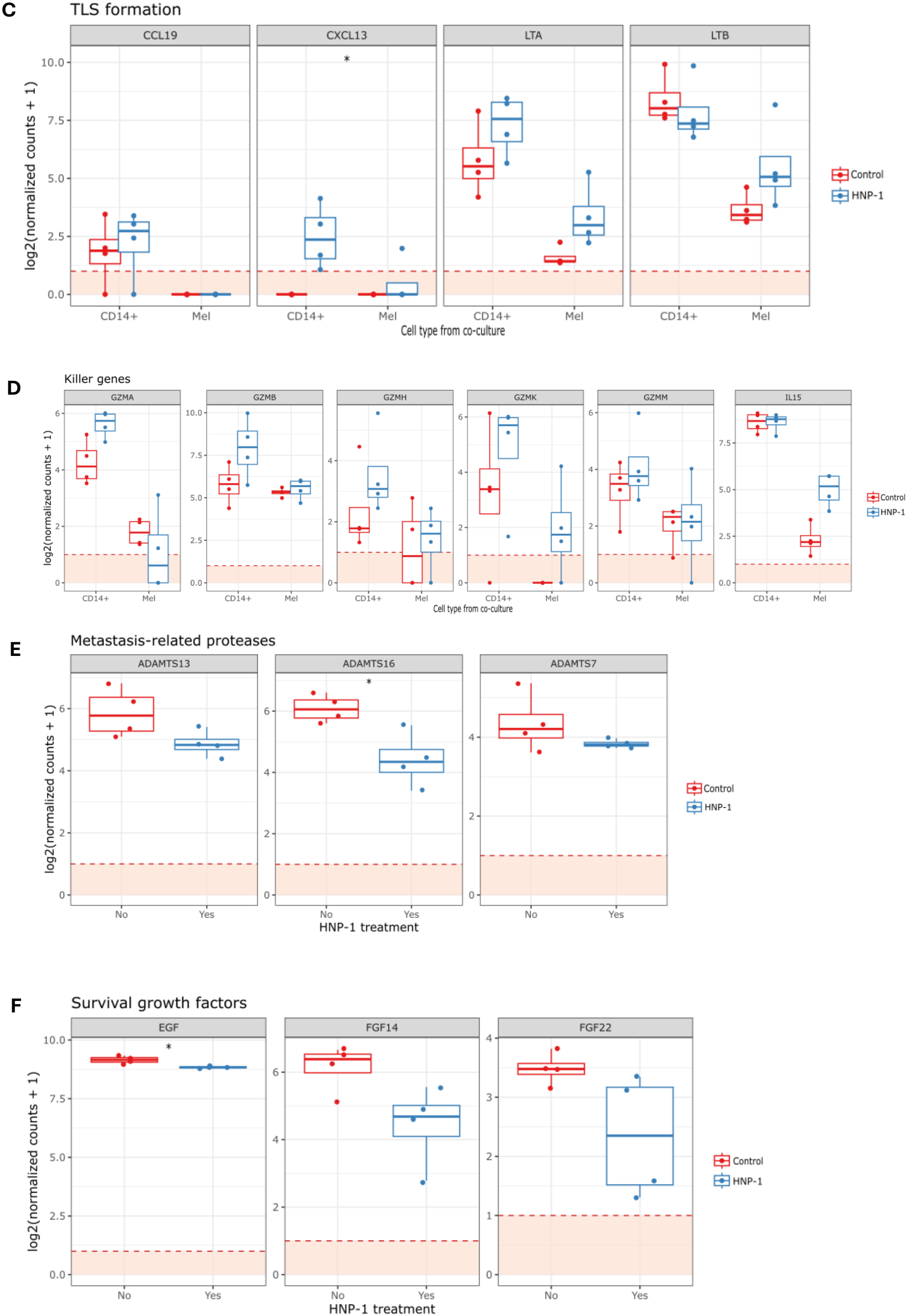
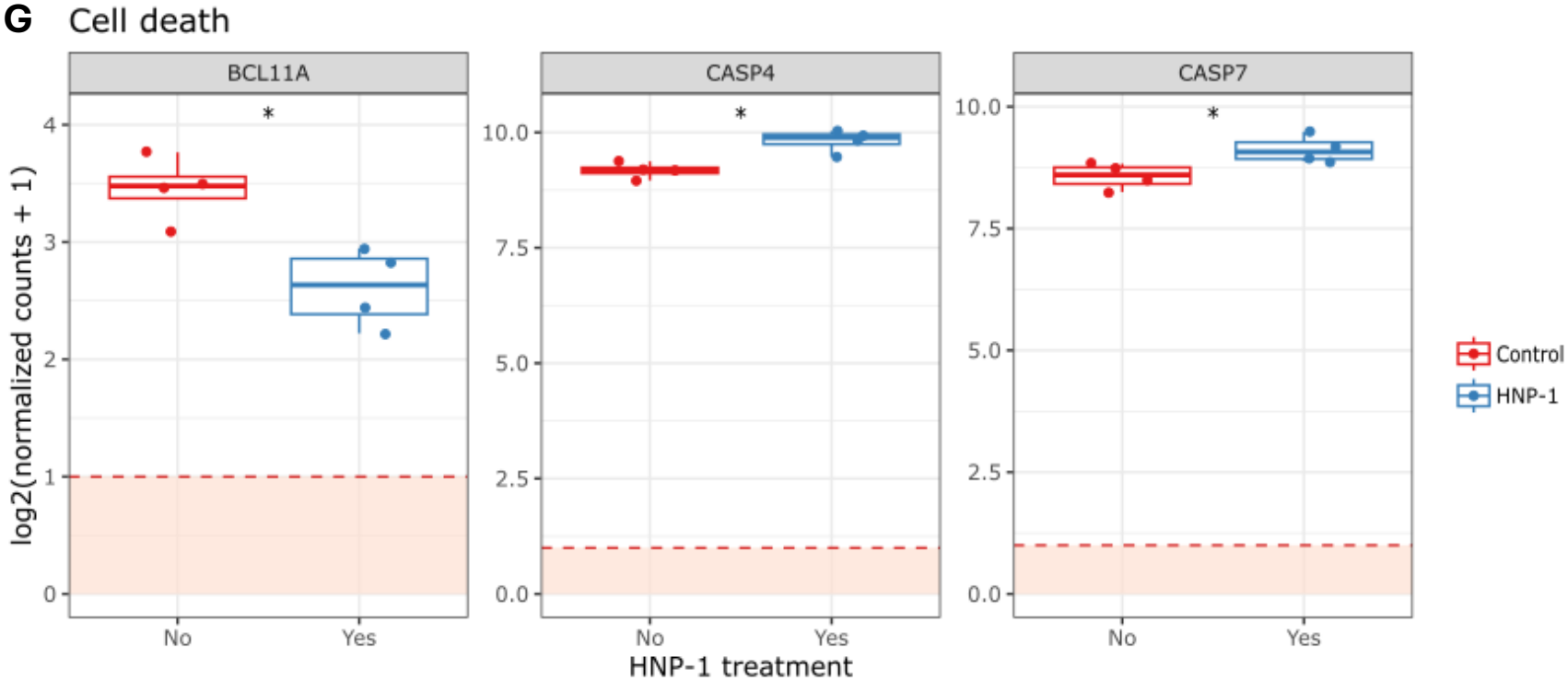
HNP-1 reshapes melanoma–PBMC co-cultures toward a pro-inflammatory, immune-recruiting and anti-tumoral transcriptional landscape. Per-sample gene expression is shown for CD45^+^CD14^+^ cells and/or melanoma (Mel) cells in presence or absence of HNP-1 (300 nM). (**A**) Chemokine expression profiles in CD14⁺ and melanoma cells. (**B**) Expression of chemokine-inducing cytokines and inflammatory mediators in CD14⁺ and melanoma cells. (**C**) Expression of genes associated with tertiary lymphoid structure (TLS) formation. (**D**) Expression of cytotoxic and killer-associated genes, including granzyme family members. (**E**) Expression of metastasis-associated protease genes in melanoma cells only. (**F**) Expression of survival and growth factor genes in melanoma cells only. (**G**) Expression of apoptosis- and cell-death-related genes in melanoma cells only. Jittered points represent individual samples (4 independent co-cultures), overlaid on boxplots showing the median and interquartile range for each condition. Expression values are displayed on the log₂(normalized counts + 1) scale, where normalized counts refer to DESeq2 size-factor–normalized gene counts, with “+1” added to avoid undefined log values. The shaded pink region marks the low-expression interval (log₂ < 1), corresponding approximately to normalized counts < 1, and the horizontal dashed line at log₂ = 1 indicates the boundary between low and robust expression. **Alt text:** RNA-sequencing of sorted melanoma cells and CD14-positive monocytes from HNP-1-treated co-cultures. HNP-1 increases expression of chemokines, inflammatory mediators, tertiary lymphoid structure-associated genes, and cytotoxic effector genes, while melanoma cells show reduced expression of tumour-promoting genes and increased expression of apoptosis-related genes, consistent with an immune-activating and anti-tumoral microenvironment.

### HNP-1 does not directly activate NK cells in melanoma co-cultures

Considering the increase in granzymes in CD14^+^ monocytes of the HNP-1-challenged melanoma/PBMCs co-cultures, we wondered whether HNP-1 may also target NK cells. Therefore, we replaced PBMCs by purified NK cells either alone or in co-culture with melanoma cells. Recombinant IL-15 was included as a positive control for NK-cell activation. Flow cytometric analysis revealed no appreciable increase in the activation marker CD69 or the degranulation marker CD107a following HNP-1 treatment compared to melanoma–NK co-cultures without HNP-1 (**Suppl. Fig. 4B**). Similarly, intracellular expression levels of perforin, granzyme A, granzyme B and granzyme K remained largely unchanged after HNP-1 exposure (**Suppl. Fig. 4A**). In contrast, IL-15 stimulation resulted in a clear increase in the CD69 activation markers, and an increase of granzyme B and TNF-a cytotoxic effector molecules in the supernatant, assessed with ELISA. HNP-1 did not induce increased secretion of granzyme B or TNF-α, whereas IL-15 induced a robust increase in both mediators (**Suppl. Fig. 4C**). Together, these findings indicate that HNP-1 does not directly activate NK cells under the conditions tested and suggest that NK cells are unlikely to represent the primary mediators of the immune activation observed in the melanoma–PBMC co-culture system.

### HNP-1 induces a pro-inflammatory and immune-activating transcriptional program in CD14⁺ monocyte monocultures

To disentangle direct effects of HNP-1 on myeloid cells from tumour-mediated crosstalk, we first analysed the transcriptional response of CD14⁺ monocyte monocultures exposed to HNP-1. Differential expression analysis revealed that HNP-1 alone is sufficient to induce a broad immune-activating transcriptional program in CD14⁺ cells. A prominent feature of this response was the upregulation of chemokines and chemokine ligands involved in recruitment of innate and adaptive immune cells (**Figure 4A**). HNP-1 stimulation significantly increased expression of multiple CC and CXC chemokines, including *CCL2*, *CCL3*, *CCL4*, *CXCL1*, *CXCL2*, *CXCL3*, *CXCL8*, and *CXCL10*, which are known to attract monocytes, neutrophils, NK cells, dendritic cells, and effector T cells. These data indicate that HNP-1 directly programs CD14⁺ monocytes to support immune cell infiltration. In line with enhanced chemokine production, HNP-1 increased expression of key chemokine-inducing and immune-activating cytokines (**Figure 4B**). Transcripts encoding *IL1A*, *IL1B*, *TNF* and *LTB* were consistently elevated following HNP-1 treatment, indicating activation of inflammatory signalling pathways that amplify chemokine cascades. Additional upregulated transcripts (such as *IL6*, and *NFKBIA) are* associated with inflammatory amplifying pathways (**Figure 4E**), further reinforcing the pro-inflammatory phenotype induced by HNP-1 in CD14⁺ monocytes. Several granzyme family members (*GZMB*, *GZMH*) and related cytotoxicity-associated genes showed a trend towards increased expression (**Figure 4C**), suggesting that HNP-1 may enhance the capacity of CD14⁺ monocytes to participate in direct or indirect tumour-cell killing. Finally, HNP-1 also promoted transcriptional programs linked to TLS formation (**Figure 4D**), through a trend towards an increasing expression of *CCL19* and *LTA*. These cytokines are central to lymphoid organisation and the establishment of local immune niches. Collectively, these data demonstrate that HNP-1 alone is sufficient to drive CD14⁺ monocytes toward an immune-activating state characterized by induction of chemokine and inflammatory transcriptional programs, increased cytotoxic potential, and expression of genes associated with lymphoid organisation, even in the absence of tumour-cell–derived signals.

**Figure 4:**
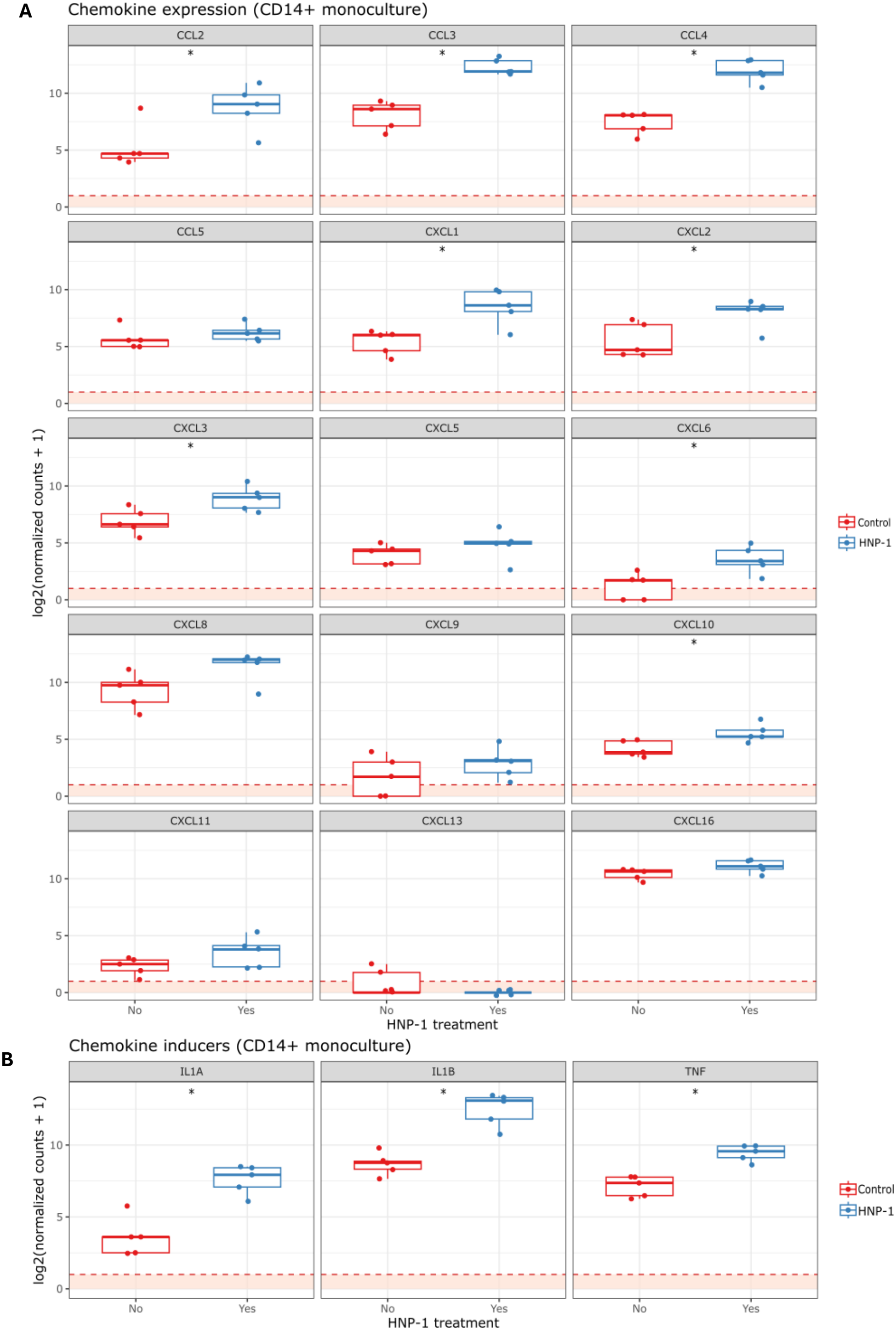
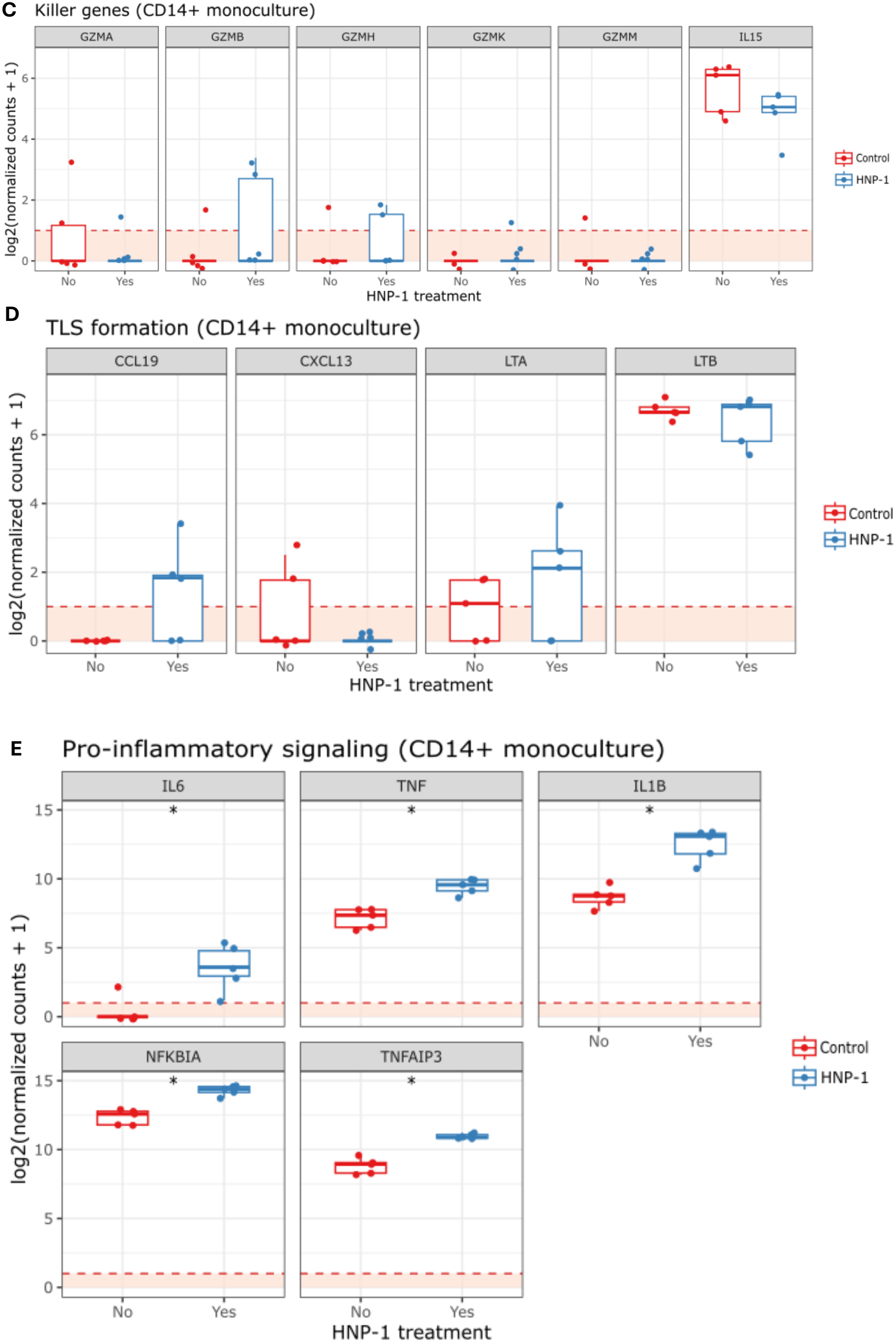
HNP-1 induces immune-activating transcriptional programs in CD14⁺ monocytes cultured in monoculture. RNA-sequencing analysis of CD14⁺ monocytes cultured in monoculture and treated with HNP-1 or vehicle control. Normalized gene expression values are shown as log2-transformed counts (+1). Each dot represents an individual biological replicate; boxes indicate median and interquartile range. (**A**) Expression of chemokines involved in recruitment of innate and adaptive immune cells. (**B**) Expression of chemokine-inducing cytokines and inflammatory mediators. (**C**) Expression of cytotoxic and killer-associated genes, including members of the granzyme family. (**D**) Expression of genes associated with tertiary lymphoid structure (TLS) formation and lymphoid organisation. (**E**) Expression of inflammatory regulator pathway genes. Jittered points represent individual samples (4 independent co-cultures), overlaid on boxplots showing the median and interquartile range for each condition. Expression values are displayed on the log₂(normalized counts + 1) scale, where normalized counts refer to DESeq2 size-factor–normalized gene counts, with “+1” added to avoid undefined log values. The shaded pink region marks the low-expression interval (log₂ < 1), corresponding approximately to normalized counts < 1, and the horizontal dashed line at log₂ = 1 indicates the boundary between low and robust expression. **Alt text:** RNA-sequencing of purified CD14-positive monocytes stimulated with HNP-1 in monoculture. HNP-1 induces inflammatory cytokines, chemokines, cytotoxicity-associated genes, and tertiary lymphoid structure-related genes, demonstrating direct activation of monocytes independent of tumour-derived signals.

### HNP-1 induces inflammatory and immune-organizing cytokine secretion in melanoma–PBMC co-cultures

For further investigation of the inflammatory programs induced by HNP-1, supernatants from melanoma–PBMC co-cultures were analysed using multiplex electrochemiluminescence immunoassays. HNP-1 stimulation consistently increased secretion of IL-6 across independent co-cultures, supporting activation of inflammatory myeloid pathways (**Figure 5A**). In addition, increased levels of the tertiary lymphoid structure (TLS)-associated chemokines CCL19 and CXCL13 (41) were detected following HNP-1 treatment, complementing the transcriptional upregulation of TLS-related genes observed in the RNA-sequencing dataset (**Figure 5B**). In contrast, cytokines associated with alternative immune polarization or immune regulation, including IL-4, IL-10 and IL-13, showed little or no consistent modulation following HNP-1 treatment (**Figure 5D-F**). Together, these protein-level measurements provide independent support for a role of HNP-1 in promoting inflammatory and immune-organizing programs within the tumour microenvironment rather than inducing a broad non-specific cytokine response.

**Figure 5.**
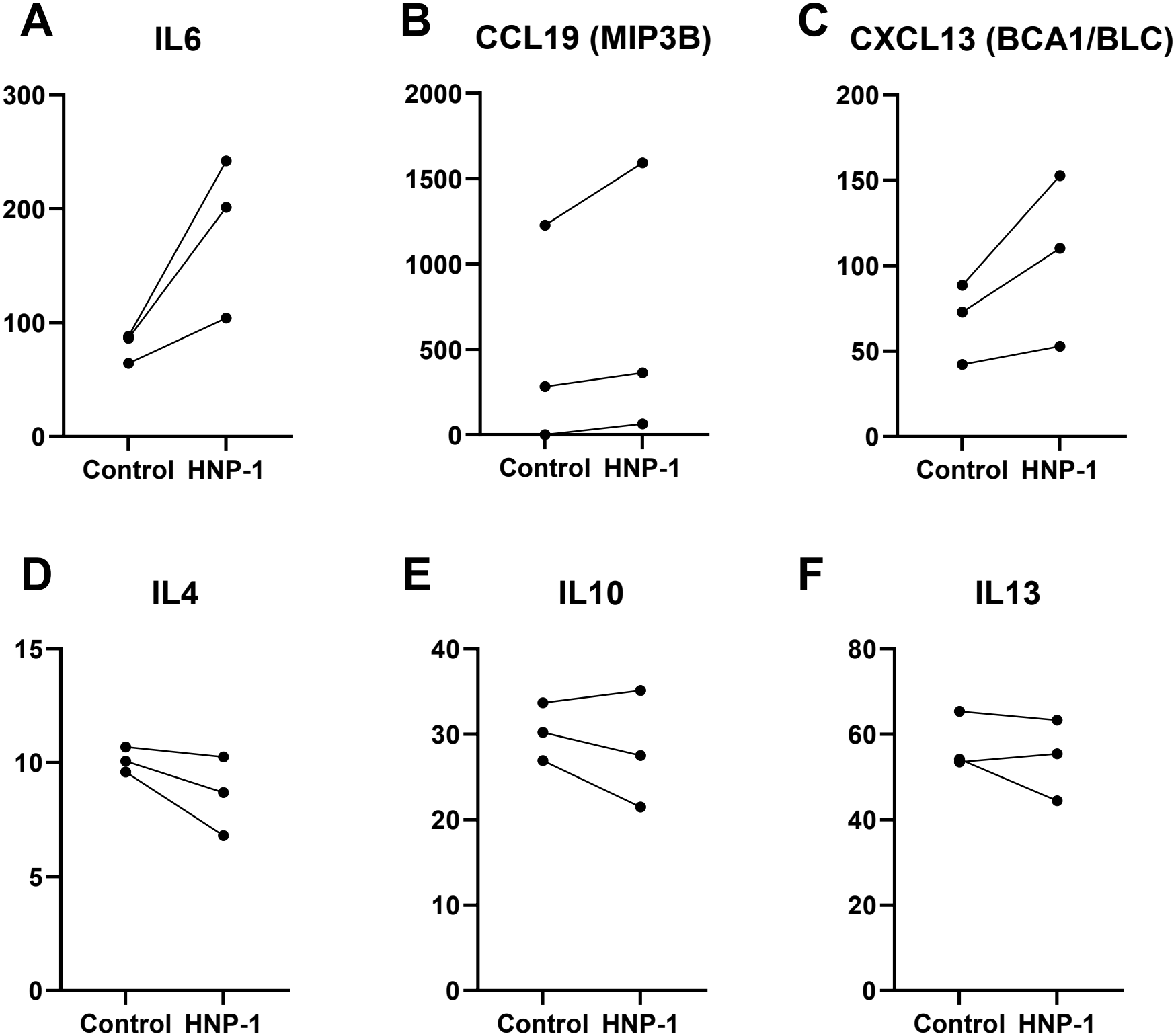
HNP-1 selectively enhances inflammatory and tertiary lymphoid structure-associated cytokine secretion in melanoma–PBMC co-cultures. Supernatants from independent SK-MEL-28 melanoma–PBMC co-cultures were collected following stimulation with HNP-1 and analysed using MSD electrochemiluminescence immunoassays. Paired measurements from the same biological co-culture are connected by lines. **(A)** IL-6 concentrations. **(B)** CCL19 (MIP-3β) concentrations. **(C)** CXCL13 (BCA1/BLC) concentrations. HNP-1 treatment was associated with increased secretion of IL-6 and the tertiary lymphoid structure (TLS)-associated chemokines CCL19 and CXCL13 across independent co-cultures. **(D)** IL-4 concentrations. **(E)** IL-10 concentrations. **(F)** IL-13 concentrations. All concentrations are in pg/mL. In contrast, cytokines associated with alternative immune polarization or immune regulation showed little or no consistent modulation following HNP-1 stimulation. Together, these data support selective induction of inflammatory and immune-organizing programs by HNP-1 rather than a broad, non-specific cytokine response. Each line represents one independent biological co-culture. Statistical comparisons were performed using a Wilcoxon matched-pairs signed-rank test (p = 0.25 for panels A–C). **Alt text:** Multiplex cytokine analysis of melanoma–PBMC co-culture supernatants. HNP-1 is associated with increased secretion of IL-6 and the tertiary lymphoid structure-associated chemokines CCL19 and CXCL13, whereas IL-4, IL-10, and IL-13 remain largely unchanged, indicating selective activation of inflammatory and immune-organizing pathways.

### Co-culturing melanoma cells and PBMCs selectively rewires HNP-induced immune programs in CD14⁺ cells

To directly compare intrinsic and context-dependent effects of HNP-1 on CD14⁺ cells, transcriptional responses observed in CD14⁺ monocultures were integrated with those from melanoma–PBMC co-cultures. Fold-change versus fold-change analyses revealed that although HNP-1 induces a strong response in CD14⁺ cells under both conditions, the identity and magnitude of responding genes are substantially influenced by the presence of additional immune cells and melanoma cells in the co-culture (**Figure 6A**). Genes responding to HNP-1 could be classified into three groups: a large monoculture-specific set, a smaller co-culture-specific set, and a core group of genes showing concordant regulation across both conditions. Immune-focused over-representation analysis of this shared gene set revealed enrichment of pathways related to cell migration and chemotaxis, inflammatory responses, cytokine responsiveness, antimicrobial peptide defence, and immune cell activation (**Figure 6B**), indicating that HNP-1 consistently engages innate immune programs in CD14⁺ cells irrespective of culture context. To gain gene-level insight into how melanoma modifies these shared programs, pathway-restricted fold-change scatter plots were generated for selected immune processes (**Figure 6C**). Genes associated with antimicrobial peptide defence, inflammatory response, leukocyte adhesion, monocyte and neutrophil chemotaxis, and cytokine response showed largely concordant regulation between monoculture and co-culture conditions, clustering along the diagonal. However, several genes displayed quantitative changes, with reduced or enhanced magnitude of induction in co-culture, indicating modulation of the HNP-driven response in the presence of the broader PBMC compartment and melanoma cells. Together, these analyses show that HNP-1 induces a conserved immune-activating transcriptional core in CD14⁺ cells, while melanoma–PBMC co-cultures selectively reshapes the range and composition of this response through immune-context–dependent mechanisms. This context-dependent rewiring highlights the importance of tumour–immune interactions in shaping the functional outcome of HNP-1–mediated immune activation.

**Figure 6.**
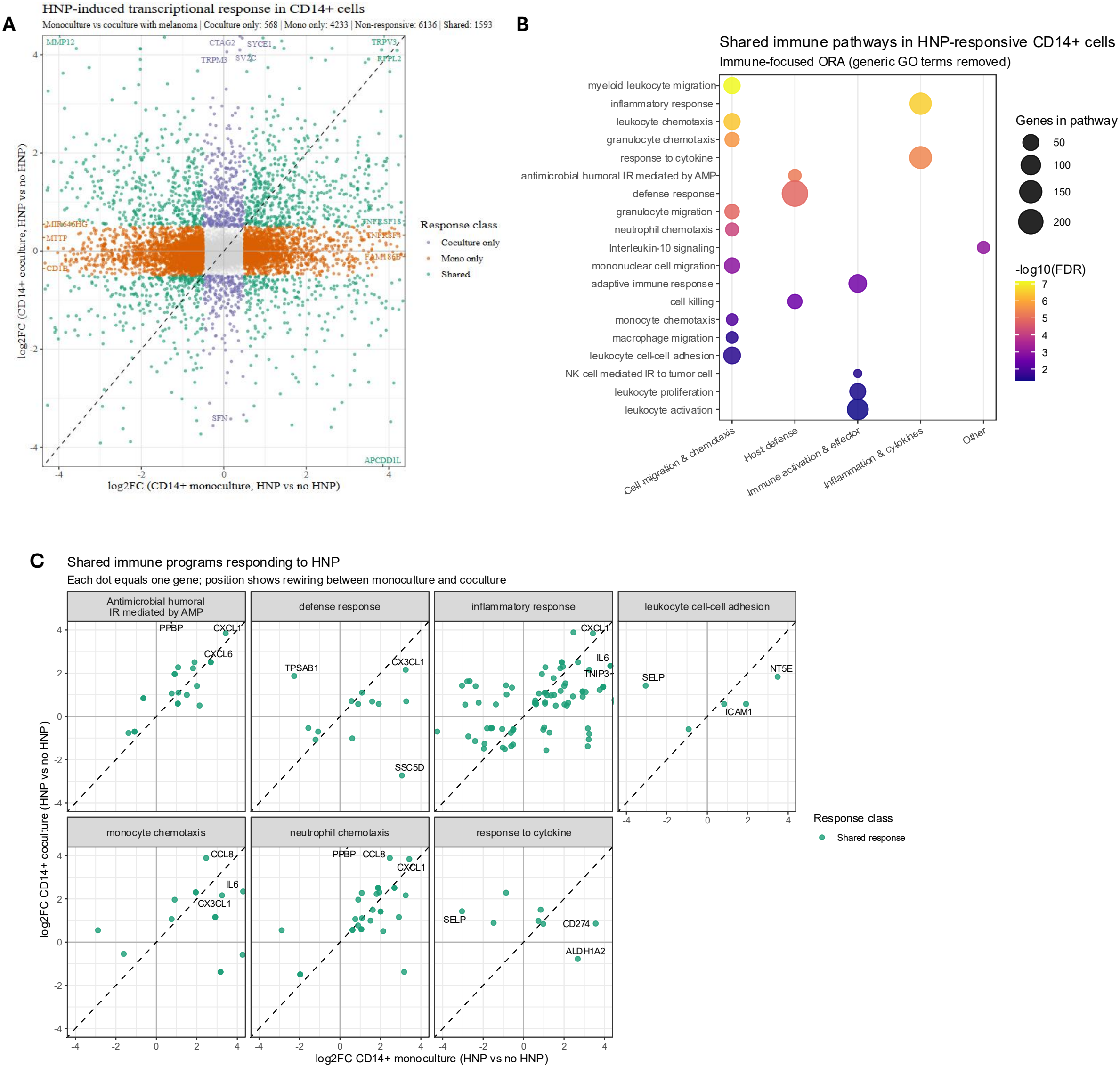
Context-dependent rewiring of HNP-induced transcriptional responses in CD14⁺ cells. **(A)** Fold-change versus fold-change scatter plot comparing HNP-induced gene expression changes in CD14⁺ monoculture (x-axis) and CD14⁺ cells from melanoma–PBMC co-cultures (y-axis). Each dot represents one gene. Colours indicate response class: shared response, monoculture-only response, or co-culture-only response. The dashed diagonal denotes equal magnitude of regulation in both conditions. **(B)** Immune-focused over-representation analysis of genes showing shared HNP-induced regulation across monoculture and co-culture. Dot size reflects the number of genes contributing to each pathway, while colour indicates statistical significance (–log₁₀ FDR). Generic GO terms were removed to highlight biologically specific immune processes. **(C)** Pathway-restricted fold-change scatter plots for selected immune programs responding to HNP-1. Each dot represents a gene annotated to the indicated pathway; axes show log₂ fold changes in CD14⁺ monoculture (x-axis) versus co-culture (y-axis). The dashed diagonal indicates equal regulation in both contexts. Selected genes are labelled to illustrate pathway-specific rewiring. Across panels, expression values are based on DESeq2 size-factor–normalized counts. These analyses illustrate that HNP-1 elicits a conserved immune transcriptional core in CD14⁺ cells, while melanoma co-culture selectively modulates the magnitude and composition of this response. **Alt text:** Integrated analysis comparing HNP-1-induced gene expression changes in CD14-positive monocytes cultured alone or within melanoma–PBMC co-cultures. HNP-1 induces a conserved immune-activating transcriptional core involving inflammatory signalling, chemotaxis, and immune activation, while the presence of tumour and immune-cell interactions modifies the magnitude and composition of these responses.

## Discussion

In this study, we first explored whether the previously suggested predictive biomarker value of HNP-1 in ICI-treated NSCLC also applies to stage IV melanoma. By integrating analyses of public melanoma patient datasets with functional *in vitro* co-culture experiments and transcriptomic profiling, we demonstrated that HNP-1 is associated with enhanced immune activation, increased anti-tumour effector pathways, and suppression of tumour-promoting mechanisms.

To assess the biomarker potential of HNP-1 in stage IV melanoma, we analysed public datasets, though we are aware that data mining of regular biopsy datasets for neutrophil transcripts must be interpreted with caution. Indeed, neutrophil transcripts are frequently underrepresented in bulk tumour transcriptomic datasets because mature neutrophils have low transcriptional activity, are technically fragile during tissue processing, and are often inefficiently captured by standard RNA-sequencing or extraction workflows (42,43).

Nevertheless, our analysis revealed a trend toward higher *DEFA1* expression in melanoma patients responding to ICI therapy compared to non-responders. Although these datasets are relatively small and not powered for definitive statistical conclusions, the reproducibility of the observed trend across cohorts strengthens the notion that neutrophil defensins may contribute to clinical ICI response in melanoma, as previously discovered by performing mass spectrometry imaging on NSCLC biopsies (15). Importantly, the stratified correlation analysis provides additional context to this observation. While *DEFA1* expression was associated with neutrophil-related genes such as *MPO* and *ELANE* in the overall cohort, this association was markedly stronger and more consistent in responders compared to non-responders. In responders, *DEFA1* expression showed moderate, significant correlations with canonical neutrophil markers, suggesting a relatively coordinated neutrophil-associated transcriptional program. In contrast, in patients with progressive disease, these correlations were attenuated or lost, indicating a disruption of this transcriptional coordination.

Notably, *DEFA1* remained strongly correlated with *DEFA3* across both groups, consistent with shared regulation of alpha-defensin genes and supporting the biological validity of the observed expression patterns. This divergence suggests that *DEFA1* expression may not simply reflect neutrophil abundance but rather the organisation and functional state of neutrophil-related gene expression programs within the tumour microenvironment.

The analysis of proteomic DEFA1/3 expression in anti-PD1-treated melanoma patients also revealed a consistent trend towards higher expression in responders compared to non-responders. However, this difference was not statistically significant and was accompanied by substantial inter-patient variability. Possibly, the different sample preparation and processing affected optimal detection of HNP expression. The inclusion of both pretreatment and on-treatment samples may also have influenced the analysis. The discovery of the biomarker potential of HNPs in NSCLC relied on mass spectrometry imaging of pretreatment biopsies. In the future immunochemical co-staining with PD-L1 can be applied in laboratories where MSI is not available. The proteomic signal appeared to be driven primarily by a subset of responders with elevated DEFA1/3 expression, suggesting that HNPs may identify a biologically distinct responder subgroup. Such heterogeneity is consistent with previous findings in melanoma, where response-associated biomarkers frequently show overlapping distributions between responders and non-responders due to the complex and multifactorial nature of the TME (44). Elevated DEFA1/3 expression in a subset of responders may reflect a more inflamed and immunologically active tumour microenvironment, potentially facilitating improved response to PD-(L)1 blockade. However, the absence of a consistent shift across all responders suggests that this mechanism is not universally present and likely interacts with additional immune and tumour intrinsic factors. Therefore, DEFA1/3 expression will likely function optimally as part of a broader biomarker signature rather than as a standalone predictor of anti-PD-1 therapy outcome. Similar multi-parameter approaches, including the IMPRES signature (a 15-gene biomarker signature validated across multiple melanoma cohorts) (36), T-cell inflamed gene-expression profiles, and combined biomarker models integrating PD-L1 expression, tumour mutational burden and immune gene signatures, have demonstrated improved predictive performance for immune checkpoint blockade response compared with individual biomarkers alone (36,45,46). Future studies evaluating DEFA1/3 together with such established biomarkers in larger patient cohorts may further clarify its clinical utility.

Using a melanoma–PBMC co-culture setup, we revealed that HNP-1 induces a fast and sustained increase in pro-inflammatory cytokine secretion, including IL-1β, IL-17, IL-8 and IFN-γ, but only in the presence of both immune cells and tumour cells. The early induction of IL-1β followed by downstream IL-17 and IFN-γ production is consistent with hierarchical inflammatory pathways (47,48), where innate immune activation precedes and promotes adaptive immune responses. Given the established role of IFN-γ in enhancing antigen presentation, promoting cytotoxic T cell activity and mediating responsiveness to ICIs (49,50), its induction provides a plausible functional link between HNP-1 presence and improved therapy outcomes. For example, IFN-γ is crucial for anti-tumour immunity in the context of CD8^+^ cytotoxic T cells, and is linked with granzyme, perforin and IL-2 production in these cells, all mediating targeted cell killing (50,51). Liu et al. demonstrated that effective ICI therapy relies on functional CD8⁺ T cell responses and IFN-γ production by these cells (50,52). Interestingly, IFN-γ and IL-17 (both detected in the supernatant of co-cultures) act synergistically to drive the production of T_H_1-associated CXCR3-activating chemokines CXCL9, CXCL10 and CXCL11 by tumour cells of multiple cancer types (including the SK-MEL co-cultures), thereby promoting recruitment of activated effector lymphocytes, including NK cells, CD8+ T cells and Th1 cells (53–55). Indeed, several studies evidenced that elevated expression of CXCR3 or its ligands is associated with increased intratumoral T-cell infiltration and favourable outcomes in melanoma (55,56). IFN-γ furthermore increases expression of MHC molecules by APCs and polarizes macrophages towards the pro-inflammatory and anti-tumoral M1-phenotype, while suppressing the M2-phenotype (57–59).

RNA-sequencing of sorted cell populations from co-cultures further revealed the underlying mechanisms downstream of HNP-1 stimulation. In both melanoma cells and CD14⁺ cells, HNP-1 stimulation was associated with increased expression of chemokines and cytokines that promote recruitment and activation of a broad range of immune effector cells, including T cells, NK cells and dendritic cells. Notably, genes implicated in TLS formation, including CCL19, CXCL13 and LTA, were upregulated in CD14+ cells following HNP-1 treatment. TLS presence within melanoma has been associated with improved immunotherapy responses and survival. Importantly, these transcriptomic findings were independently supported at the protein level, as increased secretion of CCL19 and CXCL13 was detected in HNP-1-treated co-cultures. Together, these findings suggest that HNP-1 promotes immune-organizing niches within the tumour microenvironment (60,61). In contrast, IL-4, IL-10 and IL-13 remained largely unchanged following HNP-1 stimulation. This suggests that HNP-1 does not induce a generalized cytokine response, but rather selectively activates inflammatory and immune-organizing pathways. Taken together, these findings provide orthogonal validation at the protein level for the inflammatory and TLS-associated transcriptional programs induced by HNP-1. In addition, expression of cytotoxic effector genes, including members of the granzyme (GZM) family, was elevated in CD14⁺ cells from HNP-1-stimulated co-cultures, suggesting an enhanced capacity to mediate targeted cell death (62). In melanoma cells specifically, HNP-1 exposure was associated with increased expression of IL-15, a cytokine that supports cytotoxic lymphocyte survival and function and plays an important role in anti-tumour immunity (63). At the same time, expression of metastasis-associated proteases (ADAMTS family members) was (significantly) reduced, and even though the roles of these metalloproteases in tumour biology are widely debated, in the context of metastasis a downregulation of these genes is mostly interpreted as having a positive, metastasis-limiting effect (64). Likewise, the expression of growth factor genes was reduced, with epidermal growth factor (*EGF*) displaying the most pronounced and statistically significant decrease. EGF and its receptor are targeted therapeutically in several cancer types and elevated EGF expression has been linked to the development of malignant melanoma in white European patients (65). Additionally, *BCL11A*, known as an oncogene that drives tumour progression and metastasis was significantly downregulated in the melanoma cells (66). The significant upregulation of apoptotic caspases (*CASP4* and *CASP7*) and enrichment of apoptosis-related gene sets strongly suggests that HNP-1 indirectly sensitizes melanoma cells to programmed cell death in an immune-dependent context. Indeed, in different cancer types caspase expression is reduced or inhibited, increasing the apoptosis threshold and increasing tumour cell survival (67), so the opposite effect triggered by HNP-1 is clearly in the patient’s benefit. Together, these data point to a dual effect of HNP-1: enhancement of immune effector mechanisms and attenuation of tumour-intrinsic survival and metastatic pathways. Previous work demonstrated that HNP-1 enhances antigen presentation in lung cancer co-cultures, and our observation of increased HLA expression suggests that similar mechanisms may operate in melanoma (30,68).

Several observations in the transcriptomic dataset initially suggested a potential role for NK cells, including increased expression of chemokines capable of recruiting cytotoxic lymphocytes and induction of IL-15 in melanoma cells. However, functional assessment of purified NK cells demonstrated that HNP-1 does not induce NK-cell activation, degranulation or cytokine production. In contrast, IL-15 elicited the expected responses, confirming assay sensitivity. These findings indicate that the increased inflammatory signalling observed in HNP-1–treated melanoma–PBMC co-cultures is unlikely to result from direct NK-cell activation. Instead, they support a model emerging from our monoculture and co-culture transcriptomic analyses, wherein HNP-1 directly polarizes monocytes toward an inflammatory phenotype, leading to cytokine and chemokine production that is subsequently amplified through tumour–immune crosstalk, ultimately generating an immune-permissive microenvironment. Any contribution of NK cells is therefore likely secondary to these upstream myeloid-driven effects.

The CD14⁺ monoculture experiments provided mechanistic evidence that HNP-1 directly modulates monocyte function rather than serving merely as a marker of neutrophil presence. HNP-1 directly influences monocytes toward an inflammatory and immune-organizing phenotype characterized by chemokine production, inflammatory signalling, and TLS-associated programs. Importantly, these responses occurred in the absence of tumour-derived signals, indicating that monocytes represent a cellular target of HNP-1. Together, these findings support a model in which HNP-1 acts as an alarmin that primes monocytes toward an inflammatory, chemotactic, and immune-organizing state, providing a foundation that may be further amplified through tumour–immune crosstalk.

Rather than acting primarily through direct cytotoxicity, HNP-1 appears to promote antigen presentation, immune cell recruitment, and sustained effector function, processes that are critical for successful immune checkpoint blockade. Its presence in pretreatment tumours may therefore reflect a pre-existing immune contexture that is poised for reactivation by ICIs, providing a mechanistic explanation for its predictive value as a biomarker. Consistent with the findings of Berghmans et al., incorporating HNP expression into biomarker strategies may improve patient stratification, as its inclusion substantially reduced the false-positive rate compared with existing markers alone (15). This is particularly relevant because current biomarkers incompletely capture the complexity of treatment response. Although a T cell-inflamed tumour phenotype is considered a prerequisite for responsiveness to PD-1 blockade, both inflamed and non-inflamed tumours can harbour resistance mechanisms that prevent clinical benefit (45). Additional immune-related biomarkers such as HNPs may therefore improve response prediction by more accurately reflecting the functional immune status of the tumour microenvironment. Of course, there are concerns about neutrophil presence in the TME (and human neutrophil peptides presence being the consequence of this), but this should be nuanced. Indeed, neutrophils have long carried a negative connotation in cancer biology, largely due to their frequent association with poor prognosis. Elevated neutrophil counts and neutrophil-derived signatures have therefore often been interpreted as markers of therapy resistance rather than effective anti-tumour immunity (69). However, recent studies challenge this unidimensional view and highlight functional heterogeneity among tumour-associated neutrophils. In melanoma patients undergoing immune checkpoint blockade, plasma proteomic profiling revealed that therapeutic responders exhibit increased signatures related to neutrophil degranulation and inflammatory activation, suggesting that neutrophils actively participate in successful immunotherapy rather than opposing it (70). More recently, Campbell *et al*. demonstrated that immunotherapy can induce a distinct, interferon-responsive neutrophil state that is essential for tumour control, with neutrophil activation and accumulation correlating positively with clinical outcome (71). Together, these studies indicate that neutrophils should not be regarded solely as tumour-promoting cells, but rather as functionally diverse immune effectors whose contribution to therapy response is shaped by their activation state. In conclusion, our data provide mechanistic support for the immune-stimulatory and anti-tumour effects of HNP-1 in melanoma, strengthening its candidacy as a predictive biomarker for ICI therapy. By promoting a pro-inflammatory tumour microenvironment, enhancing immune effector pathways and suppressing tumour-intrinsic dissemination and survival programs, HNP-1 emerges as a potential link between innate immune activation and durable anti-tumour immunity. These findings not only help explain observed patient response patterns, but also encourage further exploration of defensins as modulators of cancer immunotherapy responses.

## Acknowledgements

We are grateful for the technical assistance provided by An Jacobs (VITO).

## Data Availability Statement

The data underlying this article are available in the GEO Repository at https://www.ncbi.nlm.nih.gov/geo/query/acc.cgi?acc=GSE346450, and can be accessed with GSE346450.

---

**Supplementary Figure 1:**
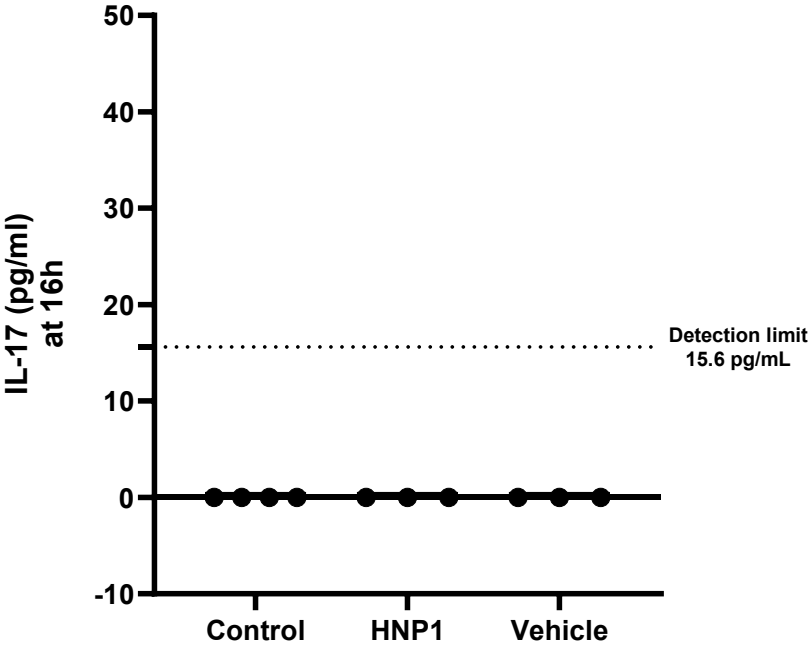
HNP-1 does not increase IL-17 16h after co-culture stimulation. IL-17 levels in supernatants of the three different co-culture conditions collected after 16 hours of stimulation were determined by ELISA. Co-cultures either remained untreated (control), or were treated with HNP-1 (28 nM) or vehicle control. Bars represent mean ± SEM.

**Supplementary Figure 2:**
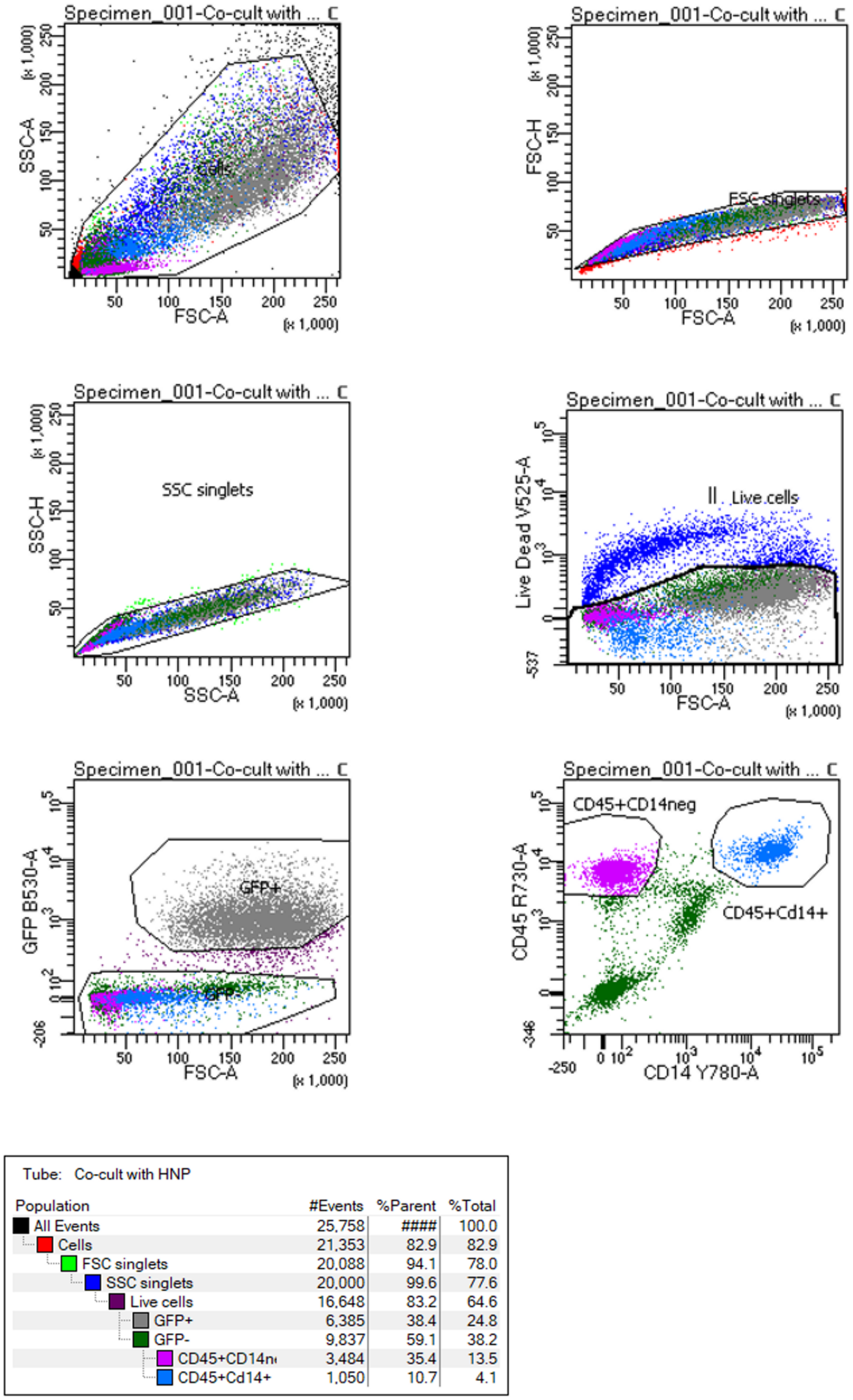
Flow cytometry gating strategy used for cell sorting on the BD FACSaria Fusion. Cell suspensions from co-culture samples were analysed by flow cytometry, and cells were gated sequentially as follows. First, cells were identified based on forward scatter area (FSC-A) versus side scatter area (SSC-A) to exclude debris and select the main cell population. Doublets were excluded by sequential gating on FSC-A versus FSC-H and SSC-A versus SSC-H, retaining singlet events only. Viable cells were identified by exclusion of Zombie Aqua–positive events. Within the live singlet population, GFP-positive and GFP-negative cells were distinguished based on GFP fluorescence. Finally, in the GFP-negative gate using CD45 and CD14 expression, monocytes were defined as CD45⁺CD14⁺ cells. Gates were drawn based on unstained controls, and the same gating strategy was applied consistently across all samples.

**Supplementary Figure 3.**
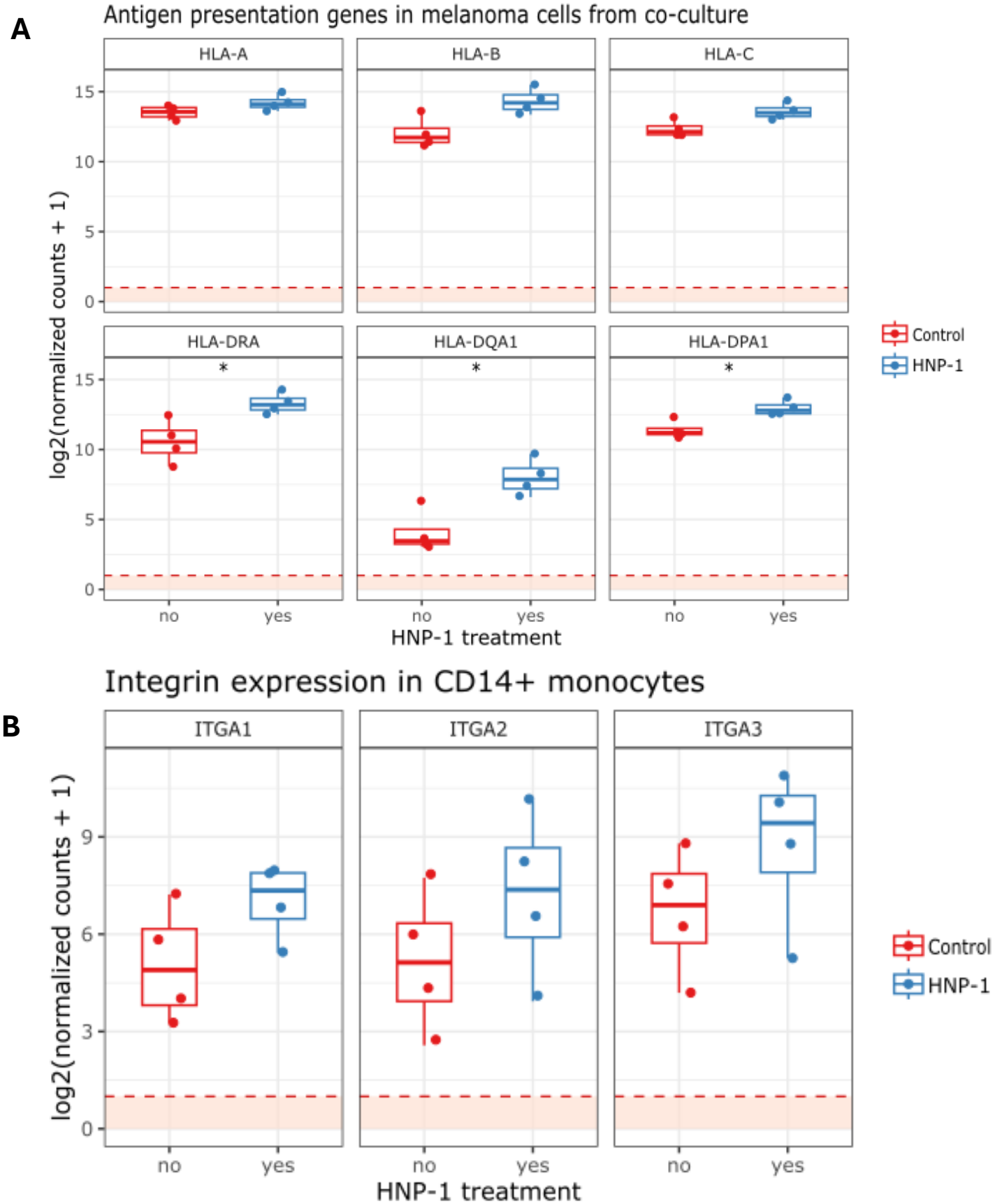
HNP-1 enhances expression of antigen presentation and adhesion-associated genes in melanoma cells and CD14⁺ monocytes. Per-sample gene expression is shown for melanoma (Mel) cells (A) or CD45⁺CD14⁺ cells (B) co-cultured in the presence or absence of HNP-1 (300 nM). (**A**) Expression of selected major histocompatibility complex (MHC) class I and class II antigen presentation genes in melanoma cells, including HLA-A, HLA-B, HLA-C, HLA-DRA, HLA-DQA1 and HLA-DPA1. (**B**) Expression of integrin genes associated with cell adhesion and migration (ITGA1, ITGA2 and ITGA3) in CD14⁺ monocytes. Jittered points represent individual samples (4 independent co-cultures), overlaid on boxplots showing the median and interquartile range for each condition. Expression values are displayed on the log₂(normalized counts + 1) scale, where normalized counts refer to DESeq2 size-factor–normalized gene counts, with “+1” added to avoid undefined log values. The shaded pink region marks the low-expression interval (log₂ < 1), corresponding approximately to normalized counts < 1, and the horizontal dashed line at log₂ = 1 indicates the boundary between low and robust expression.

**Supplementary Figure 4:**
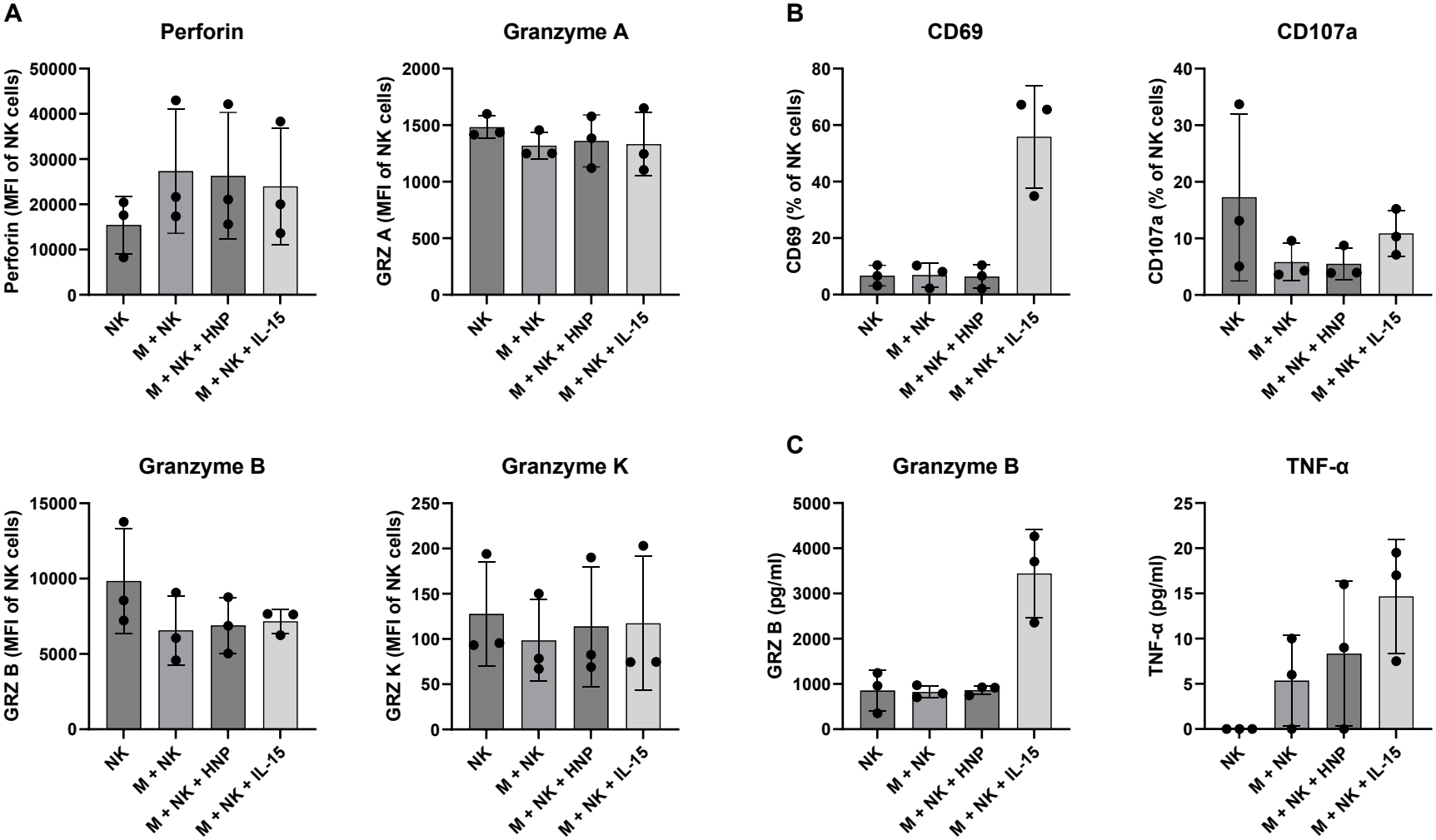
HNP-1 does not directly activate NK cells in melanoma co-cultures. NK cells were cultured alone (NK) or co-cultured with SK-MEL-28 melanoma cells (M + NK) in the presence or absence of HNP-1. Recombinant IL-15 was included as a positive control. (**A**) Flow cytometric analysis of intracellular perforin, granzyme A (GRZ A), granzyme B (GRZ B) and granzyme K (GRZ K) expression in NK cells. (**B**) Frequency of CD69⁺ and CD107a⁺ NK cells. (**C**) Granzyme B and TNF-α concentrations in culture supernatants measured by ELISA. HNP-1 treatment did not induce measurable NK-cell activation or effector molecule production, whereas IL-15 induced robust activation responses.

**Supplementary Table 1:** Antibodies and reagents used for flow cytometry and cell sorting.

| **Antigen / Reagent** | **Fluorochrome** | **Clone** | **Supplier** |
|---|---|---|---|
| CD45 | AF700 | HI30 | BioLegend |
| CD14 (cell sorting) | PE-Cy7 | 61D3 | eBioscience |
| CD3 | PerCP-Cy5.5 | SK7 | Life Technologies |
| CD14 (NK panel) | PerCP-Cy5.5 | 61D3 | Life Technologies |
| CD16 | BUV395 | 3G8 | BD Biosciences |
| CD19 | PerCP-Cy5.5 | HIB19 | BioLegend |
| CD123 | PerCP-Cy5.5 | 6H6 | BioLegend |
| CD56 | BV421 | NCAM16.2 | BD Biosciences |
| CD69 | APC-R700 | FN50 | BD Biosciences |
| CD107a (LAMP-1) | PE | H4A3 | BioLegend |
| Granzyme A | PE | CB9 | Life Technologies |
| Granzyme B | BV510 | GB11 | BD Biosciences |
| Granzyme K | eFluor 660 | G3H69 | Life Technologies |
| Perforin | Alexa Fluor 488 | δG9 | BD Biosciences |
| Zombie Aqua™ Viability Dye | Zombie Aqua | – | BioLegend |
| **Additional reagent** | **Catalog number** | **Supplier** |  |
| FcγR Blocking Reagent | 130-059-901 | Miltenyi Biotec |  |
| BD Fixative Solution | 51-2090KZ | BD Biosciences |  |
| BD Perm/Wash Buffer | 51-2091KZ | BD Biosciences |  |
| Brilliant Stain Buffer | 563794 | BD Biosciences |  |
| Fixable Viability Stain 620 | Not specified | BD Biosciences |  |

